# Cell type- and layer-specific cholinergic control of basal amygdala inputs in the dorsomedial prefrontal cortex

**DOI:** 10.64898/2026.12.11.773362

**Authors:** Mária R. Karlócai, Norbert Hájos

**Affiliations:** The Linda and Jack Gill Institute for Neuroscience, Indiana University, Bloomington, IN, 47405, USA; Department of Psychological and Brain Sciences, Indiana University Bloomington, Bloomington, IN, 47405, USA; ‘Lendület’ Laboratory of Network Neurophysiology, HUN-REN Institute of Experimental Medicine, Budapest, 1083, Hungary

## Abstract

The dorsomedial prefrontal cortex (dmPFC) and basal nucleus of the amygdala (BA) are reciprocally connected and contribute to various cognitive functions. Basal forebrain cholinergic neurons project to both regions and profoundly modulate their functions. Previous studies have established synaptic mechanisms underlying cholinergic control of dmPFC inputs within the BA, but how cholinergic receptor activation regulates BA afferents in the dmPFC remains poorly understood. Here, we examined the cholinergic sensitivity of excitatory BA synapses onto dmPFC neurons using *in vitro* electrophysiology combined with optogenetics. Pharmacological activation of cholinergic receptors with carbachol (Cch) suppressed optically evoked excitatory postsynaptic currents (oEPSCs) in layer 2/3 pyramidal cells, but not in layer 5b pyramidal cells. This suppression was reversed by the muscarinic acetylcholine receptor antagonist atropine. BA inputs onto BA-projecting dmPFC pyramidal cells were also suppressed by Cch; this effect was reversed by the M2/M4 muscarinic receptor antagonist AF-DX 116, but not by the CB1 cannabinoid receptor antagonist AM251. Cch also reduced BA inputs onto fast-spiking basket cells in both layers 2/3 and 5b and onto layer 2/3 somatostatin interneurons. These effects were reversed by AF-DX 116, but not by AM251. In contrast, BA inputs onto layer 5b somatostatin interneurons were sensitive to Cch, but neither AF-DX 116 nor AM251 reversed the suppression. Cch significantly increased short-term facilitation at BA afferents only in layer 5b fast-spiking basket cells, at both 5 and 20 Hz. Thus, cholinergic receptor activation suppresses BA synaptic inputs onto the examined dmPFC neuron types through a CB1 receptor independent mechanism, while BA inputs onto the overall population of layer 5b pyramidal cells show little Cch sensitivity. Because layer 5b pyramidal cells provide major subcortical outputs from the dmPFC, these findings suggest that cholinergic signaling may differentially regulate local signal processing and subcortical output.

## Introduction

The medial prefrontal cortex (mPFC), particularly its dorsal portion (dmPFC), which comprises the anterior cingulate and prelimbic cortices, is reciprocally connected with the basal nucleus of the amygdala (BA)(Little and Carter, 2013, Manoocheri and Carter, 2022, McDonald, 1991, McDonald et al., 1996, McGarry and Carter, 2017). These interconnected regions participate in several functions in humans, including outcome evaluation, reward anticipation, responses to loss, and emotion regulation (Gao et al., 2021, Gazit et al., 2020, Hampton et al., 2007, Sladky et al., 2022, Sladky et al., 2021, Sokol-Hessner et al., 2013). They also contribute to fear-related processes in both humans (Ahs et al., 2015, Belleau et al., 2018, Chen et al., 2021) and rodents (Arruda-Carvalho and Clem, 2014, Burgos-Robles et al., 2017, Klavir et al., 2017, Orsini et al., 2011, Ortiz et al., 2019, Senn et al., 2014). Specifically, activation of the BA-to-dmPFC projection can bias behavior toward defensive responding when threat- and reward-predictive cues compete (Burgos-Robles et al., 2017). BA afferents in the dmPFC have a characteristic innervation pattern, terminating predominantly in layers 2/3 and 5b, where they excite both pyramidal cells and interneurons (Cheriyan et al., 2016, Little and Carter, 2013, McGarry and Carter, 2017, Nagy-Pal et al., 2023). Importantly, BA-driven excitation differs between cell types even within a given dmPFC layer (Cummings and Clem, 2020, Little and Carter, 2013, Manoocheri and Carter, 2022), allowing information to be routed selectively through local circuits.

Cholinergic signaling profoundly modulates cortical activity, particularly during attention and arousal (Goard and Dan, 2009, Gritton et al., 2016, Howe et al., 2017, Parikh et al., 2007, Pinto et al., 2013). Basal forebrain cholinergic neurons innervate the dmPFC, targeting both superficial and deep layers (Bloem et al., 2014). A subset of these neurons also projects to the BA (Barabas et al., 2024), positioning this neuromodulatory system to regulate communication between the two regions. A recent study demonstrated that stimulation of basal forebrain cholinergic terminals suppresses the firing of mPFC-projecting BA neurons (Kimchi et al., 2024). Cholinergic signaling can also suppress synaptic transmission at axons originating in the dmPFC (Tryon et al., 2023). Both actions in the BA are mediated by muscarinic acetylcholine receptors (Kimchi et al., 2024, Tryon et al., 2023). Conversely, a previous study showed that activation of M1 muscarinic receptors induces long-term depression of BA afferents in layer 5 of the dmPFC (Maksymetz et al., 2019). These field-potential recordings established that BA inputs to the dmPFC are sensitive to muscarinic modulation. However, they left open which dmPFC neuron types receive BA inputs that are sensitive to cholinergic receptor activation and whether this action changes short-term plasticity at these afferents.

We addressed these questions by optogenetically stimulating BA axons and recording optically evoked excitatory postsynaptic currents (oEPSCs) in pyramidal cells and interneurons in dmPFC layers 2/3 and 5b. We compared oEPSC amplitudes and short-term plasticity at baseline and after application of the cholinergic receptor agonist carbachol (Cch). The strength of BA input can change from one spike to the next, shaping when repeated BA activity excites pyramidal cells and recruits local inhibition (Manoocheri and Carter, 2022, McGarry and Carter, 2017). Cholinergic modulation of these dynamics could therefore influence which dmPFC neurons respond to amygdala signals, and when they respond.

## Methods

### Experimental animals

All procedures involving animals were performed according to the institutional guidelines at Indiana University Bloomington Institutional Animal Care and Use Committee. Every effort was made to minimize animal suffering and the number of animals used. For this study, the following mouse lines with C57Bl/6 background were obtained from The Jackson Laboratory: WT mice (JAX, #000664), Pvalb-IRES-Cre (JAX, #017320), Ai14 reporter line (CAG-LSL-tdTomato, JAX, #007914), Sst-IRES-Cre (JAX, #028864). The offspring of Sst-IRES-Cre and Ai14, were generated in the local vivarium. Adult males and females were used for all investigations. Mice were housed in same-sex groupings (2-4 per cage). Housing was in a temperature- and humidity-controlled vivarium under a 12 h light/dark cycle.

### Viruses and their injections

Deep anesthesia was induced and maintained using isoflurane (1–2% concentration, 2–4 l/min flow rate) and mice were secured in a stereotaxic frame (David Kopf Instruments) during the virus injections. To express excitatory opsins in BA neurons, AAV5-CaMKIIa-hChR2(H134R)-mCherry (gift from Karl Deisseroth, Addgene viral prep # 26975-AAV5 ; http://n2t.net/addgene: 26975; RRID:Addgene_26975), AAV5-CaMKIIa-hChR2(H134R)-EYFP (gift from Karl Deisseroth, Addgene viral prep #26969-AAV5; http://n2t.net/addgene:26969; RRID:Addgene_26969) (Lee et al., 2010) or AAV9-Syn-ChrimsonR-tdT (gift from Edward Boyden, Addgene viral prep #59171-AAV9; http://n2t.net/addgene:59171; RRID:Addgene_59171) (Klapoetke et al., 2014) was injected into the BA of either experimental group (from Bregma, 1.5 mm and AP, 3.1 mm ML, 4.25 mm DV; 200 nl/site bilaterally with 1 nl/s speed). To visualize the PV interneurons in the dmPFC, we injected AAV1-hSyn-DIO-mCherry (gift from Bryan Roth, Addgene viral prep #50459-AAV1; http://n2t.net/addgene:50459; RRID:Addgene 50459) to the dmPFC of Pvalb-IRES-Cre mice (from Bregma, 1.7 mm and AP, 0.3 mm ML, 1.2 mm DV; 200 nl/site bilaterally with 1 nl/s speed). To visualize BA-projecting dmPFC neurons, AAVrg-CAG-tdTomato (gift from Edward Boyden, Addgene viral prep #59462-AAVrg; http://n2t.net/addgene:59462; RRID:Addgene_59462) was injected into the BA of wild type mice (from Bregma, 1.5 mm and AP, 3.1 mm ML, 4.25 mm DV; 200 nl/site bilaterally with 1 nl/s speed). The glass pipette containing the AAVs was slowly withdrawn 5 min after injection. Protein expression was allowed for 4-5 weeks before the animals were sacrificed for *in vitro* electrophysiological recordings.

### Acute brain slice electrophysiology

#### Slice preparation

Animals were deeply anaesthetized with isoflurane, then decapitated and the brain was removed and placed into ice cold cutting solution (in mM): sucrose, 205.2; KCl, 2.5; NaHCO_3_, 26; CaCl_2_, 0.5; MgCl_2_, 5; NaH_2_PO_4_, 1.25; and glucose, 10, bubbled with 95% O_2_ and 5% CO_2_. Using the same solution, the brain was cut into 200-µm-thick coronal slices containing the PFC region with a Leica vibratome (VT1200S) and placed in a submerged-type chamber in ACSF containing (in mM): NaCl, 126; KCl, 2.5; NaHCO_3_, 26; CaCl_2_, 2; MgCl_2_, 2; NaH_2_PO_4_, 1.25; glucose, 10 saturated with 95% O_2_ and 5% CO_2_ (pH = 7.2 – 7.4) at 36°C, which was then gradually cooled down to 22 – 24°C. Recordings were carried out in the same ACSF at 33 – 36 °C, slices were kept up to 6 hours.

#### Electrophysiology and data analysis

Patch pipettes were pulled (Narishige PC-100 Vertical Puller or P1000 Sutter Instruments) from thick-walled borosilicate glass capillaries with an inner filament (1.5 mm outer diameter, 0.86 mm inner diameter; Sutter Instruments). Pipette resistance was 5-7 MΩ when filled with the intracellular solution containing (in mM): K-gluconate, 130; KCl, 5; MgCl_2_, 2; EGTA, 0.05; creatine phosphate, 10; HEPES, 10; ATP, 2; GTP, 1; biocytin, 7 (pH = 7.3; 290–300 mOsm). Recordings were obtained using a Multiclamp 700B amplifier (Molecular Devices) and signals were filtered at 10 kHz (Bessel filter) and digitized at 50 kHz with DigiData 1550B AD converter (Molecular Devices). Data were collected and analyzed using pClamp 10.4 or pClamp11.2 (Molecular Devices) and OriginPro 2018 and 2025 (OriginLab) software. Cells were visualized using an infrared differential interference contrast (DIC) method using an Olympus BX61WI microscope with a 40X water immersion objective (NA=0.8). Fluorescent protein expression in neurons was visualized with the aid of a mercury arc lamp and an sCMOS camera (Andor Technology). Light activation of excitatory opsin-expressing axon terminals was controlled by a Mightex Polygon 400 Illuminator (Mightex) using 470 nm (blue light) and 617 nm (red light) wavelengths. LED light intensity was set to the maximal value inducing postsynaptic currents without seeing action currents, in most cases to 100% (range 5-100%), light intensity was not changed during drug conditions. The series resistance was <25 MΩ and was not compensated. Both series and input resistance were monitored throughout the experiment by delivering voltage steps with an amplitude of -5 mV. If the series resistance changed more than 20% during an experiment, the data was discarded.

#### Firing pattern analysis of dmPFC neurons

For firing pattern analysis, neurons were recorded in current-clamp mode at a holding potential of -65 mV. Voltage responses were tested with a series of hyperpolarizing and depolarizing square pulses of current with 800 ms duration and amplitudes between -150 and +200 pA.

#### Characterizing BA inputs on dmPFC neurons

Excitatory opsin was injected into the BA region, dmPFC neurons were recorded at a holding potential of -65 mV and oEPSCs were evoked by four 2-ms-long light pulses at 5 or 20 Hz repeated every 8 s. In all recordings, LED intensity was set to the highest value that did not induce an action current or, in most cases, to 100%.

#### Drug applications

After establishing the whole-cell configuration, we waited at least 3 minutes before recording a 3-5 minute baseline period. We then washed in 5 μM Cch for 5-7 minutes before recording oEPSCs for 3 mins in the continued presence of Cch. To measure oEPSC amplitudes in the presence of antagonists, we allowed at least 15 minutes for wash-in (5 μM atropine, 10 μM AF-DX 116, 2 μM AM251) and then recorded oEPSCs for additional 5 minutes.

#### Post hoc cell identification and analysis

After the recordings, slices were placed into a fixative solution containing 4% paraformaldehyde in 0.1 M phosphate buffer (pH 7.4) to enable *post hoc* visualization of biocytin-filled neurons by applying fluorophore-conjugated streptavidin (Cy3-SA or Alexa488-SA; dilution 1:10,000; Sigma-Aldrich, St Louis, MO, USA, and Molecular Probes, Eugene, OR, USA, respectively). Slices were mounted in Vectashield (Vector Laboratories) and confocal images were taken using a Nikon A1R microscope using a 20x objective (NA 0.45; *z* step size: 1 µm, *xy*: 0.31 µm per pixel) and a 60x oil objective for higher magnification (NA 1.40; *z* step size: 0.25 µm, *xy*: 0.08 µm per pixel). Interneurons were identified by their reporter protein content and distinct firing pattern, while pyramidal cells were identified based on their slower membrane kinetics and their distinctive firing pattern characterized by regular spiking and characteristic after-hyperpolarization. In this study, we included only fast-spiking interneurons that had basket cell morphology based on the morphology of their dendritic tree and axonal arborization (Nagy-Pal et al., 2023).

#### Statistical analysis

After individually measuring the amplitude of at least 15 light-evoked events for each cell and each drug, statistical tests were applied. To assess statistical significance in the case of datasets with normal distribution Paired t test and one-way ANOVA was used, for non-normal distribution based on the Shapiro–Wilk test, a Sign test or Kruskal-Wallis ANOVA was applied. P<0.05 was considered statistically significant. Statistics were performed using Origin 2018 and 2025.

## Results

To functionally characterize BA inputs to distinct dmPFC neurons and their cholinergic modulation, we studied three neuron types: pyramidal cells; fast-spiking basket cells, which innervate the perisomatic region of pyramidal cells (Karube et al., 2004, Nagy-Pal et al., 2023); and somatostatin (SST)-expressing interneurons, which mainly target pyramidal cell dendrites (Wang et al., 2004). We studied each neuron type separately in layer 2/3 (L2/3) and layer 5b (L5b), as we and others have found that BA inputs preferentially target these two layers within the dmPFC (Manoocheri and Carter, 2022, Nagy-Pal et al., 2023).

To excite and visualize BA projections in the dmPFC, we injected an AAV encoding an excitatory opsin into the BA (Fig. 1A–B). After 4–5 weeks, we prepared acute brain slices containing the dmPFC and recorded optically evoked excitatory postsynaptic currents (oEPSCs) using whole-cell patch-clamp recordings. L2/3 pyramidal cells, identified by their morphology and firing patterns (Fig. 1C–D), displayed robust oEPSCs upon light stimulation (Fig. 5A). Wash-in of carbachol (Cch) significantly decreased oEPSC amplitude (Fig. 1E). In L2/3 pyramidal cells, Cch reduced oEPSC amplitude by 40% (Fig. 5B), and the muscarinic acetylcholine receptor antagonist atropine reversed this reduction (Fig. 1E). These findings indicate that the Cch-induced decrease resulted from muscarinic receptor activation. When we tested BA inputs to L5b pyramidal cells (Fig. 1F–G), we found that oEPSC amplitudes were significantly smaller than those recorded in L2/3 pyramidal cells (Fig. 5A). At the population level, BA inputs to L5b pyramidal cells showed little to no sensitivity to Cch (Figs. 1H and 5B), and atropine had no effect on evoked response amplitude (Fig. 1H).

**Figure 1.**
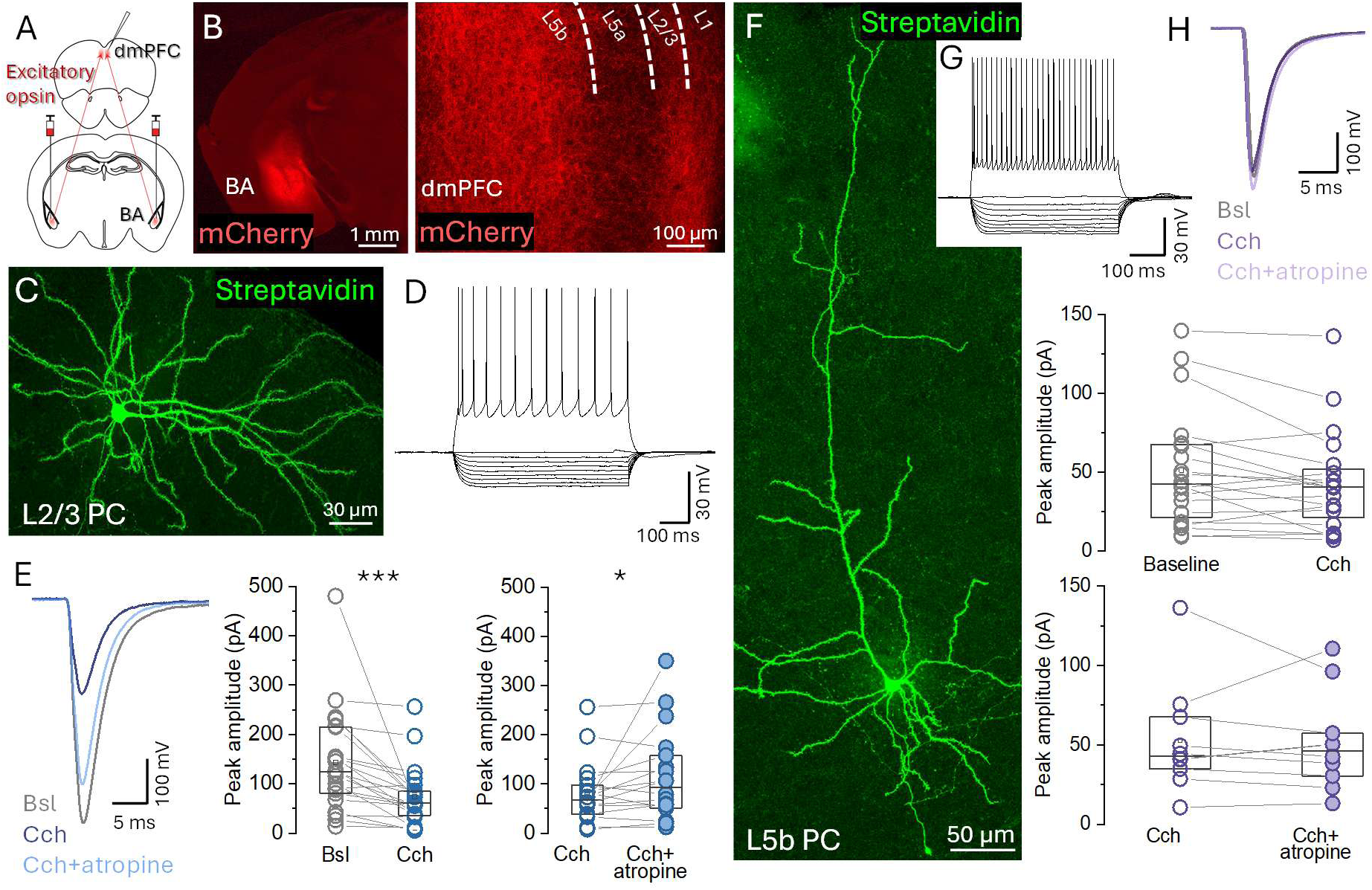
Carbachol modulates BA-evoked synaptic responses in dmPFC L2/3 and L5b pyramidal cells. (A) Experimental strategy. (B) mCherry expression at the BA injection site (left) and labeled BA axons in the dmPFC (right). (C) Representative biocytin-filled L2/3 pyramidal cell (PC) recorded in the dmPFC. (D) Example voltage responses to increasing current steps in the cell shown in C. (E) Left, representative optically evoked EPSCs (oEPSCs) recorded from an L2/3 pyramidal cell at baseline (Bsl), in Cch, and in Cch + atropine. Traces were averaged from 12-15 individual events. Middle, oEPSC peak amplitudes at baseline (124.61 pA; 77.44 and 215.96 pA) and in Cch (60.81 pA; 35.20 and 88.35 pA; n = 22, P = 1.1 × 10⁻⁵, sign test). Right, oEPSC peak amplitudes in Cch (67.90 pA; 37.11 and 100.82 pA) and in Cch + atropine (92.89 pA; 44.27 and 161.83 pA; n = 18, P = 0.03, sign test). (F) Representative biocytin-filled L5b pyramidal cell. (G) Example voltage responses to increasing current steps in the cell shown in F. (H) Upper, representative oEPSCs recorded from an L5b pyramidal cell at baseline, in Cch, and in Cch + atropine. Middle, oEPSC peak amplitudes at baseline (42.57 pA; 19.82 and 67.89 pA) and in Cch (40.49 pA; 19.07 and 53.31 pA; n = 20, P = 0.26, sign test). Lower, oEPSC peak amplitudes in Cch (42.73 pA; 33.26 and 69.48 pA) and in Cch + atropine (46.39 pA; 28.52 and 67.03 pA; n = 10, P = 0.75, sign test). Data are presented as median; Q1 and Q3. Each dot represents the peak amplitude of the averaged oEPSC from one neuron under the indicated recording condition.

To target fast-spiking basket cells in the dmPFC, we injected AAV1-hSyn-DIO-mCherry bilaterally into the dmPFC of *Pvalb*-Cre mice and AAVs encoding an excitatory opsin bilaterally into the BA. We targeted interneurons based on their mCherry expression and confirmed their identity by their fast-spiking firing patterns (Fig. 2A–C and 2F–G). In L2/3 fast-spiking basket cells, light pulses evoked oEPSCs similar in amplitude to those recorded in L2/3 pyramidal cells (Fig. 5A). These oEPSCs also showed similar sensitivity to Cch (Figs. 2D and 5B). Previous studies have identified two distinct mechanisms that may underlie cholinergic suppression of postsynaptic currents. First, activation of presynaptic M2/M4 muscarinic receptors can decrease synaptic transmission (Guo et al., 2012, Palacios-Filardo et al., 2021, Tryon et al., 2023, Wang and Yuan, 2009). Second, activation of postsynaptic M1/M3 receptors can trigger retrograde signaling that activates presynaptic CB1 cannabinoid receptors and decreases synaptic release (Fukudome et al., 2004, Makara et al., 2007, Neu et al., 2007). To determine whether M2/M4 and/or CB1 receptors mediate the Cch-induced decrease in oEPSC amplitude at BA inputs, we tested the M2/M4 muscarinic receptor antagonist AF-DX 116 and the CB1 receptor antagonist AM251. The Cch-induced reduction in oEPSC amplitude was significantly reversed after AF-DX 116 wash-in (Fig. 2E, left), whereas AM251 had no effect (Fig. 2D, E, right). Similarly, oEPSCs evoked by stimulating BA afferents in L5b fast-spiking basket cells decreased significantly after Cch wash-in (Figs. 2H and 5B). This effect was reversed by AF-DX 116 but not by AM251 (Fig. 2H, I).

**Figure 2.**
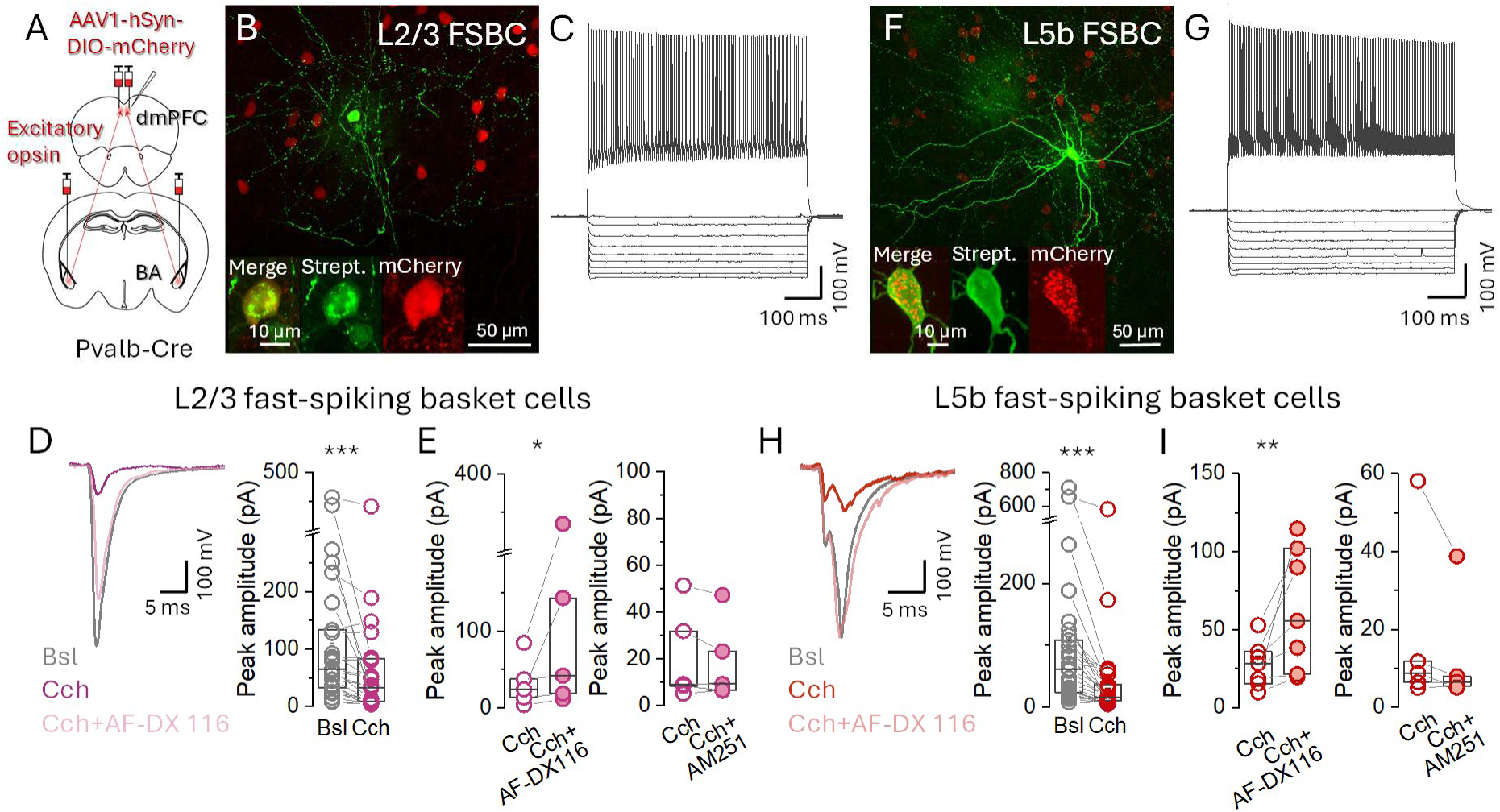
Carbachol modulates BA-evoked synaptic responses in fast-spiking basket cells across dmPFC layers. (A) Experimental strategy. (B) Representative biocytin-filled L2/3 fast-spiking basket cell (FSBC) from a Pvalb-Cre mouse; Cre-dependent mCherry expression identifies PV-positive cells. (C) Voltage responses to increasing current steps in the cell shown in B. (D) Left, representative averaged oEPSCs, each averaged from 12–15 individual events, recorded at baseline (Bsl), in Cch, and in Cch + AF-DX 116. Right, oEPSC amplitudes in L2/3 fast-spiking basket cells at baseline (64.32 pA; 31.09 and 144.93 pA) and in Cch (32.48 pA; 7.85 and 83.05 pA; n = 26, P = 9.72 × 10⁻5, sign test). (E) Left, oEPSC amplitudes in Cch (23.95 pA; 8.27 and 60.95 pA) and in Cch + AF-DX 116 (41.76 pA; 14.76 and 239.25 pA; n = 5, P = 0.03, sign test). Right, oEPSC amplitudes in Cch (9.13 pA; 6.69 and 41.57 pA) and in Cch + AM251 (9.19 pA; 6.34 and 35.18 pA; n = 5, P = 0.5, sign test). (F) Representative biocytin-filled L5b fast-spiking basket cell. (G) Voltage responses to increasing current steps in the cell shown in F. (H) Left, representative averaged oEPSCs recorded at baseline (Bsl), in Cch, and in Cch + AF-DX 116. Right, oEPSC amplitudes in L5b fast-spiking basket cells at baseline (61.93 pA; 22.59 and 112.01 pA) and in Cch (15.51 pA; 9.27 and 44.31 pA; n = 29, P = 8.32 × 10⁻⁶, sign test). (I) Left, oEPSC amplitudes in Cch (28.32 pA; 9.76 and 35.75 pA) and in Cch + AF-DX 116 (55.57 pA; 19.56 and 102.13 pA; n = 7, P = 0.02, sign test). Right, oEPSC amplitudes in Cch (8.78 pA; 5.71 and 34.93 pA) and in Cch + AM251 (6.44 pA; 5.26 and 23.37 pA; n = 5, P = 0.5, sign test). Data are presented as median; Q1 and Q3. Each dot represents the peak amplitude of the averaged oEPSC from one neuron under the indicated recording condition.

The third neuron type we investigated comprised SST interneurons, which we targeted based on tdTomato expression in offspring of *Sst*-Cre and Ai9 reporter lines (Fig. 3A–B and 3E). These interneurons showed characteristic firing accommodation (Fig. 3C, G). As in the previous experiments, we injected AAVs encoding an excitatory opsin bilaterally into the BA 4–5 weeks before recording. oEPSCs evoked by light stimulation of BA afferents in L2/3 SST interneurons were sensitive to Cch, which significantly decreased their amplitude (Figs. 3D and 5B). AF-DX 116, but not AM251, reversed this suppression (Fig. 3E). In L5b SST interneurons, oEPSCs evoked by stimulating BA afferents were also suppressed after Cch wash-in (Figs. 3H and 5B). Neither AF-DX 116 nor AM251, however, reversed the decrease in oEPSC amplitude (Fig. 3H, I).

**Figure 3.**
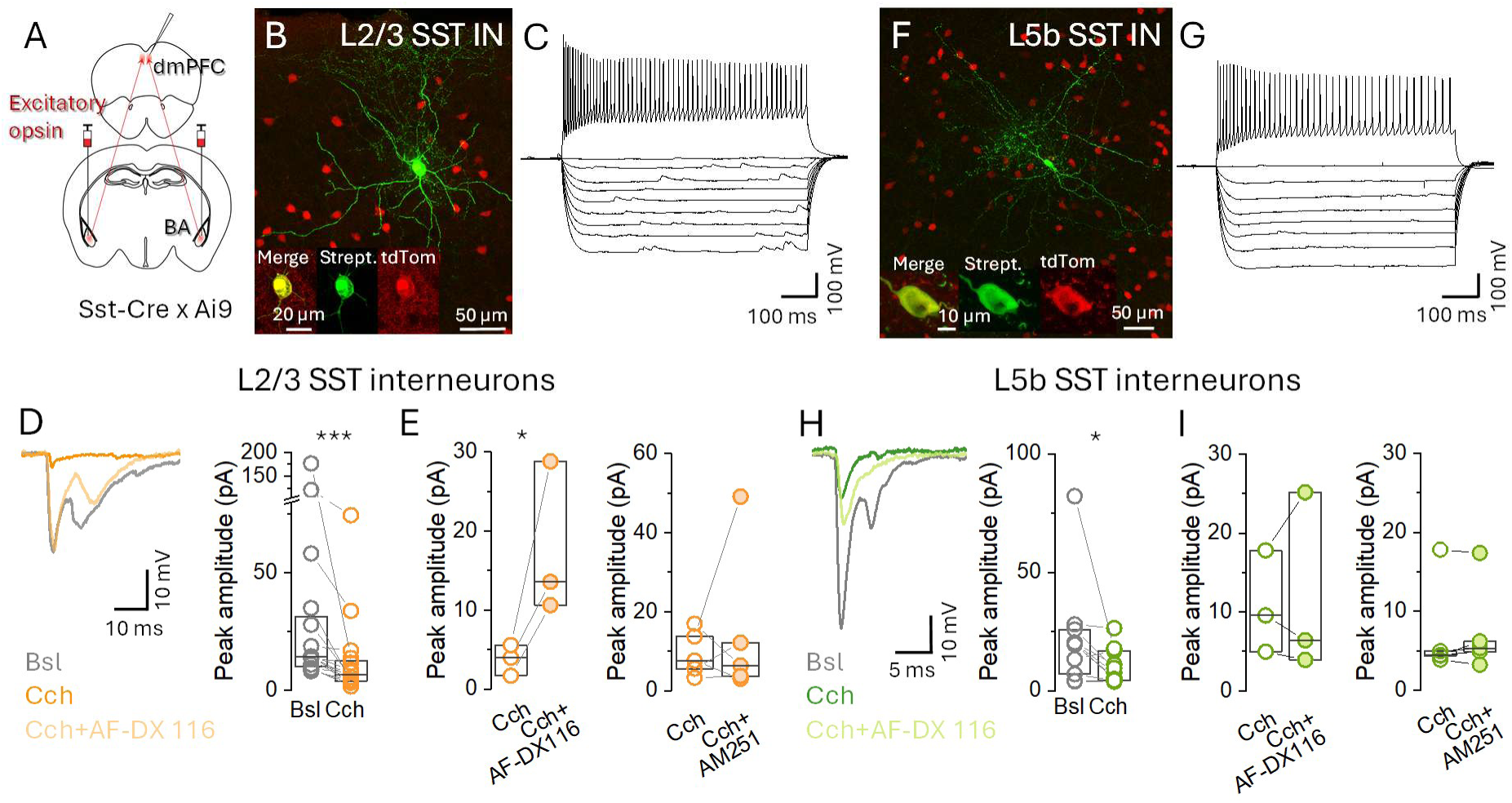
Carbachol modulates BA-evoked synaptic responses in dmPFC SST interneurons across layers. (A) Experimental strategy. (B) Representative biocytin-filled L2/3 somatostatin interneuron (SST IN) from an Sst-Cre × Ai9 mouse, identified by tdTomato expression. (C) Voltage responses to increasing current steps in the cell shown in B. (D) Left, representative oEPSC traces, each averaged from 12–15 individual events, recorded from an L2/3 SST interneuron at baseline (Bsl), in Cch, and in Cch + AF-DX 116. Right, oEPSC amplitudes at baseline (14.36 pA; 9.84 and 33.18 pA) and in Cch (6.57 pA; 3.92 and 13.22 pA; n = 16, P = 3.05 × 10⁻⁵, sign test). (E) Left, oEPSC amplitudes in Cch (3.73 ± 1.95 pA) and in Cch + AF-DX 116 (17.67 ± 9.77 pA; n = 3, P = 0.05, paired-samples *t* test). Right, oEPSC amplitudes in Cch (7.59 pA; 4.40 and 15.55 pA) and in Cch + AM251 (6.35 pA; 3.02 and 30.64 pA; n = 5, P = 0.5, sign test). (F) Representative biocytin-filled L5b SST interneuron. (G) Voltage responses to increasing current steps in the cell shown in F. (H) Left, representative averaged oEPSCs recorded from an L5b SST interneuron at baseline, in Cch, and in Cch + AF-DX 116. Right, oEPSC amplitudes at baseline (19.83 pA; 6.98 and 25.85 pA) and in Cch (7.67 pA; 4.46 and 16.95 pA; n = 11, P = 0.03, sign test). (I) Left, oEPSC amplitudes in Cch (9.55 pA; 4.95 and 17.81 pA) and in Cch + AF-DX 116 (6.40 pA; 3.93 and 25.15 pA; n = 3, P = 1, sign test). Right, oEPSC amplitudes in Cch (4.46 pA; 4.13 and 11.38 pA) and in Cch + AM251 (5.33 pA; 4.07 and 11.79 pA; n = 5, P = 0.5, sign test). Data are presented as median; Q1 and Q3, or mean±SD. Each dot represents the peak amplitude of the averaged oEPSC from one neuron under the indicated recording condition.

In general, SST interneurons in both L2/3 and L5b received small synaptic inputs from the BA, even at maximal light intensity, indicating that they are not major targets of BA inputs (Figs. 3D, H and 5A). Pyramidal cells and fast-spiking basket cells, by contrast, had significantly larger oEPSCs (Fig. 5A), suggesting that BA input may excite these neurons more strongly than SST interneurons (P < 0.001, Kruskal–Wallis test followed by Dunn’s post hoc test; Fig. 5A). To identify differences among neuron categories in the Cch sensitivity of their BA inputs, we compared baseline-normalized oEPSC amplitudes during Cch application. The Kruskal–Wallis test showed significant differences among groups (P = 0.003). Dunn’s post hoc test revealed differences between L5b pyramidal cells and L5b fast-spiking basket cells (P = 0.002) and between L5b pyramidal cells and L2/3 SST interneurons (P = 0.01).

Next, we tested which antagonist reversed the Cch-induced suppression of oEPSCs evoked by stimulating BA afferents in pyramidal cells. As shown in Figs. 1E, H and 5B, BA inputs to only a subset of pyramidal cells were sensitive to Cch. We therefore asked whether this sensitivity was associated with the projection target of these neurons. dmPFC pyramidal cells that project to the BA receive strong reciprocal BA input (Cheriyan et al., 2016, Little and Carter, 2013, Manoocheri and Carter, 2022). We tested whether Cch suppressed oEPSCs evoked by stimulating BA axons in BA-projecting dmPFC pyramidal cells in L2/3 and L5b. To label these cells, we injected AAVretro-CAG-tdTomato into the BA together with AAVs encoding excitatory opsins (Fig. 4A). We identified BA-projecting pyramidal cells by their tdTomato expression (Fig. 4B) and regular-spiking phenotype (Fig. 4C). oEPSC amplitude in BA-projecting pyramidal cells was significantly reduced by Cch (Figs 4D and 5B). AF-DX 116, but not AM251, reversed the Cch-induced reduction (Fig. 4E).

**Figure 4.**
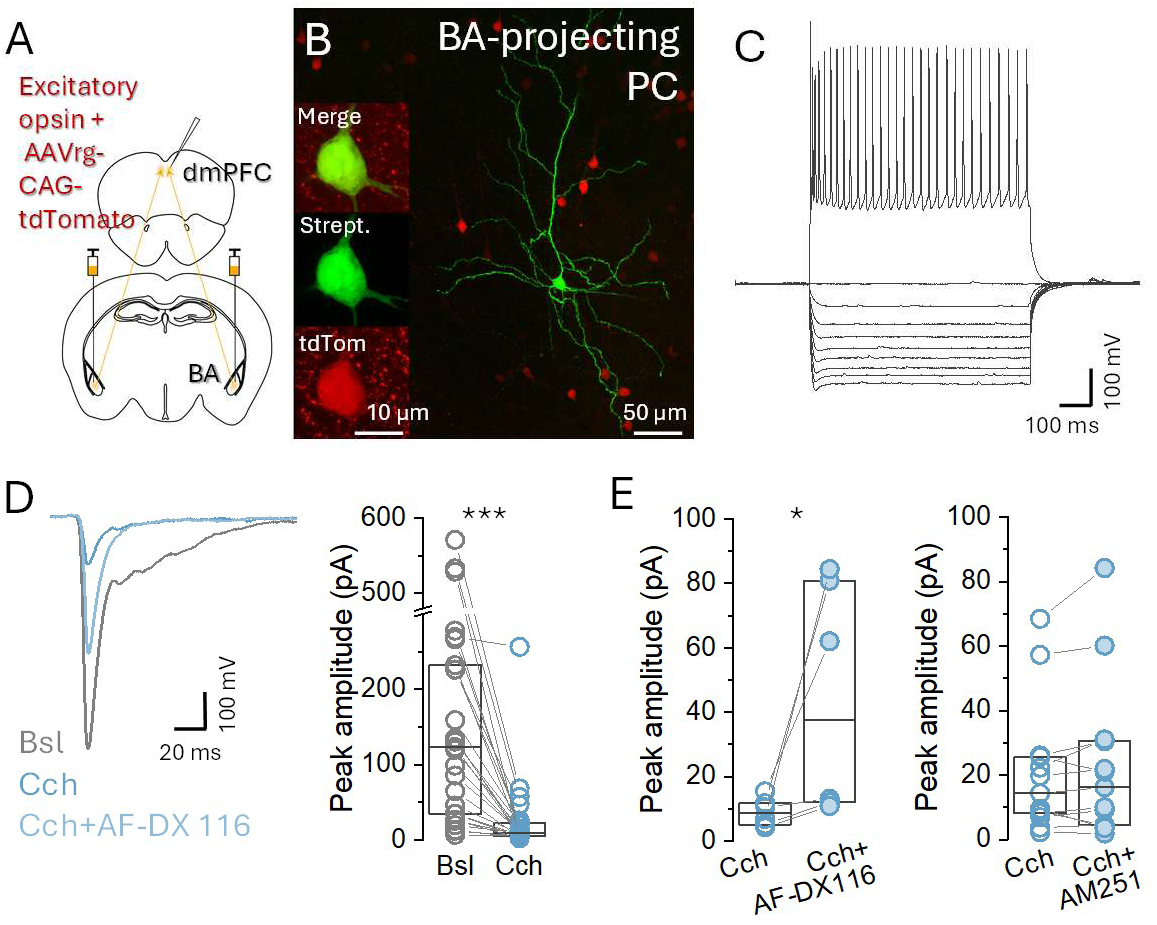
Carbachol modulates BA-evoked responses in BA-projecting dmPFC pyramidal cells. (A) Experimental strategy. (B) Representative biocytin-filled pyramidal cell retrogradely labeled from the BA with tdTomato, identifying it as a BA-projecting pyramidal cell. (C) Example voltage responses to increasing current steps in the cell shown in B. (D) Left, representative oEPSCs, each averaged from 12–15 individual events, recorded at baseline (Bsl), in Cch, and in Cch + AF-DX 116. Right, oEPSC amplitudes at baseline (123.35 pA; 34.54 and 232.24 pA) and in Cch (9.53 pA; 2.26 and 22.28 pA; n = 27, P = 2.81 × 10⁻⁷, sign test). (E) Left, oEPSC peak amplitudes in Cch (8.66 pA; 4.22 and 12.55 pA) and in Cch + AF-DX 116 (37.58 pA; 11.77 and 81.73 pA; n = 6, P = 0.02, sign test). Right, oEPSC amplitudes in Cch (14.33 pA; 7.51 and 25.83 pA) and in Cch + AM251 (16.16 pA; 4.46 and 30.72 pA; n = 13, P = 0.13, sign test). Data are presented as median; Q1 and Q3. Each dot represents the peak amplitude of the average oEPSC from one neuron under the indicated recording condition.

Finally, we investigated the effect of Cch on short-term plasticity at BA afferents. We calculated the ratio of the second to the first response (P2/P1) and the fourth to the first response (P4/P1) in oEPSC trains evoked at 5 or 20 Hz, before and during Cch application. We included only pyramidal cells and fast-spiking basket cells in these analyses (Fig. 6), as SST interneurons showed small and variable responses to BA axon stimulation (Fig. 5A). Overall, Cch had a modest effect on these ratios. However, both P2/P1 and P4/P1 increased significantly in L5b fast-spiking basket cells at 5 Hz, and P4/P1 increased significantly at 20 Hz (Fig. 6B–E, Table 1). We then compared the Cch-induced relative changes in P2/P1 and P4/P1 among cell types. Across the frequencies tested, L5b fast-spiking basket cells differed significantly from the other cell categories in P2/P1 at 5 Hz and in both P2/P1 and P4/P1 at 20 Hz (Fig. 6F-I, Table 2). These findings indicate that cholinergic receptor activation changes how BA inputs to L5b fast-spiking basket cells respond during spike trains, relatively favoring later responses.

**Figure 5.**
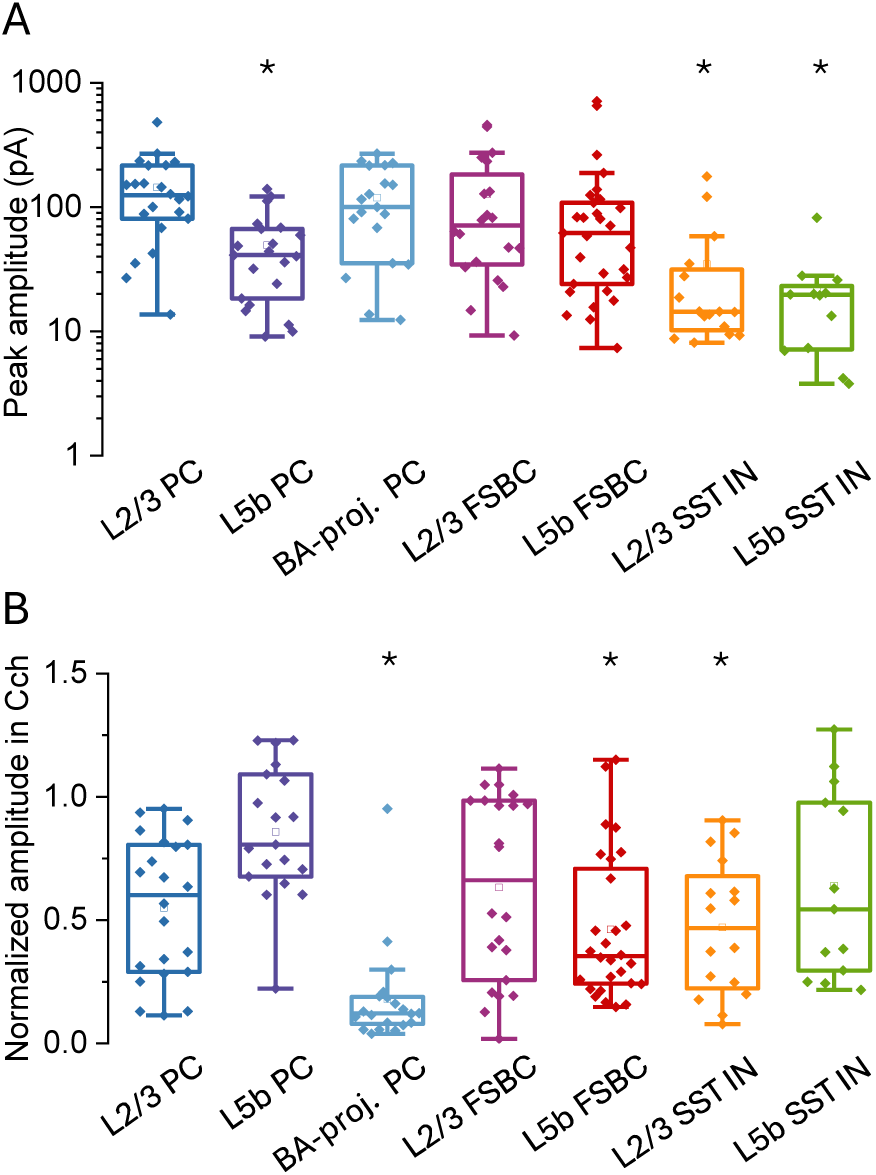
BA-evoked oEPSC amplitudes and carbachol effects across dmPFC cell types. (A) Distribution of oEPSC amplitudes across pyramidal cells (L2/3 PC: 124.61 pA; 77.44 and 215.96 pA; L5b PC: 41.15 pA; 17.34 and 67.49 pA, BA-proj. PC 100.15 pA; 12.38 and 215.48 pA), fast-spiking basket cells (L2/3 FS BC: 71.02 pA; 33.73 and 207.96 pA; L5b FS BC: 61.93 pA; 22.59 and 112.01 pA), and SST interneurons (L2/3 SST IN: 14.01 pA; 9.43 and 21.02 pA; L5b SST IN: 19.83 pA; 6.98 and 25.85 pA). The Kruskal–Wallis test showed a difference among groups (P = 1.12 × 10⁻⁷). Dunn’s post hoc test showed differences between L2/3 PC and L5b PC (P = 0.02), L2/3 PC and L2/3 SST IN (P = 3.02 × 10⁻⁵), BA-proj PC and L2/3 SST IN (P=0.002), BA-proj. PC and L5b SST IN (P=8.9×10⁻^4^), L2/3 PC and L5b SST IN (P = 1.72 × 10⁻⁵), L2/3 FSBC and L2/3 SST IN (P = 0.009), L2/3 FSBC and L5b SST IN (P = 0.004), L5b FSBC and L2/3 SST IN (P = 0.05), and L5b FSBC and L5b SST IN (P = 0.02). (B) oEPSC amplitudes in Cch, normalized to each cell’s baseline response, in the same cell groups (L2/3 PC: 0.60; 0.29 and 0.82; L5b PC: 0.81; 0.22 and 1.09; BA-proj. PC: 0.12; 0.08 and 0.19; L2/3 FSBC: 0.66; 0.24 and 0.98; L5b FSBC: 0.35; 0.24 and 0.73; L2/3 SST IN: 0.47; 0.21 and 0.71; L5b SST IN: 0.54; 0.27 and 1.02). The Kruskal–Wallis test showed a difference among groups (P = 3.46 × 10⁻8). Dunn’s post hoc test showed differences between L2/3 PC and BA-proj. PC (P = 0.001), L5b PC and BA-proj. PC (P = 5.35 × 10⁻^9^), L5b PC and L5b FSBC (P = 0.01), BA-proj. PC and L2/3 FSC (P = 4.87× 10⁻^5^), BA-proj. PC and L5b FSC (P = 0.01), BA-proj. PC and L5b SST IN (P = 6.36× 10⁻^4^) and between L5b PC and L2/3 SST IN (P = 0.05). Data are presented as median; Q1 and Q3. Boxes show the median and interquartile range (IQR; Q1–Q3); whiskers extend to the most extreme values within 1.5 × IQR. Asterisks show the significant differences.

**Figure 6.**
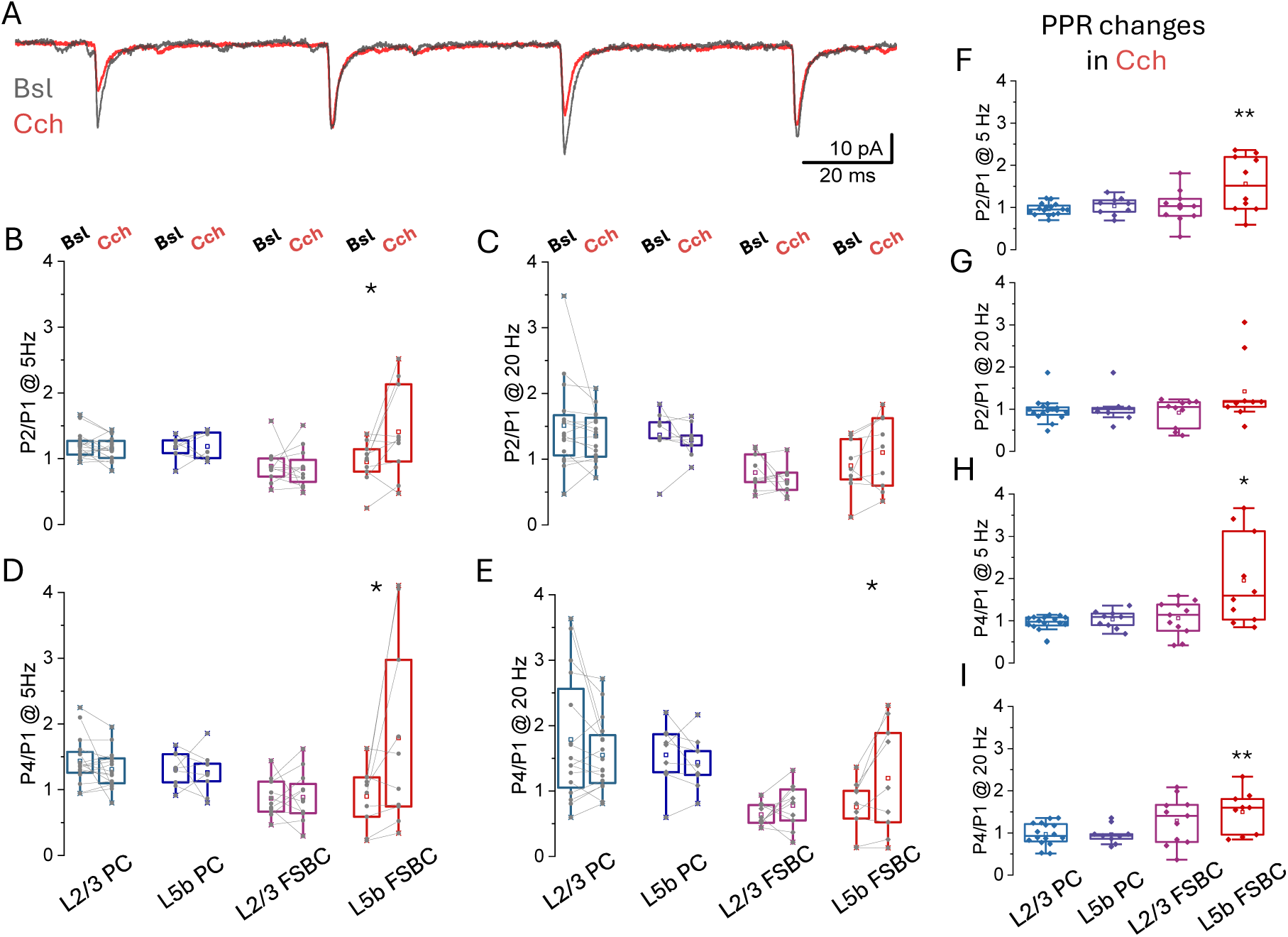
Carbachol effects on paired-pulse ratios (PPR) evoked by BA afferent stimulation across dmPFC cell types. (A) Representative traces illustrating the paired-pulse ratio (PPR) at baseline and in Cch. (B, C) P2/P1 values at baseline and in Cch at 5 Hz (B) and 20 Hz (C). (D, E) P4/P1 values at baseline and in Cch at 5 Hz (D) and 20 Hz (E). Each plot includes data from L2/3 pyramidal cells (PCs), L5b PCs, L2/3 fast-spiking basket cells (FSBCs), and L5b FSBCs. PPR values and statistical results are provided in Table 1. (F, G) Relative changes in P2/P1 in Cch at 5 Hz (F) and 20 Hz (G). (H, I) Relative changes in P4/P1 in Cch at 5 Hz (H) and 20 Hz (I). The cell types compared are L2/3 PCs, L5b PCs, L2/3 FSBCs, and L5b FSBCs. Statistical comparisons were performed using one-way ANOVA followed by Bonferroni’s post hoc test; details are provided in Table 2.

**Table 1.** Statistical results from paired-samples *t* tests comparing paired-pulse ratio (PPR) values at baseline and in Cch for pyramidal cells and fast-spiking basket cells in L2/3 and L5b. Statistically significant values are shown in bold.

| Cell type | P2/P1 @ 5 Hz | P2/P1 @ 20 Hz | P4/P1 @ 5 Hz | P4/P1 @ 20 Hz |
|---|---|---|---|---|
| L2/3 PC Bsl | 1.21±0.20 | 1.37; 1.03, 1.70 | 1.44±0.36 | 1.79±0.97 |
| L2/3 PC Cch | 1.15±0.17 | 1.38; 1.03, 1.65 | 1.31±0.29 | 1.55±0.56 |
| L5b PC Bsl | 1.17±0.17 | 1.34; 1.30, 1.61 | 1.31±0.25 | 1.55±0.47 |
| L5b PC Cch | 1.19±0.21 | 1.29; 1.14, 1.47 | 1.26±0.32 | 1.44±0.40 |
| L2/3 FSBC Bsl | 0.85; 0.73, 1.00 | 0.80±0.26 | 0.87±0.28 | 0.64±0.16 |
| L2/3 FSBC Cch | 0.81; 0.62, 1.03 | 0.67±0.22 | 0.89±0.39 | 0.78±0.34 |
| L5b FSBC Bsl | 0.95±0.32 | 0.90±0.42 | 0.89±0.44 | 0.75±0.42 |
| L5b FSBC Cch | 1.41±0.69; **p=0.04** | 1.10±0.55 | 1.79±1.43; **p=0.05** | 1.20±0.85; **p=0.03** |

**Table 2.** Statistical results comparing Cch-induced changes in paired-pulse ratios (PPR) among pyramidal cells and fast-spiking basket cells in L2/3 and L5b. Statistically significant values are shown in bold.

| Cell type | P2/P1 @ 5 Hz | P2/P1 @ 20 Hz | P4/P1 @ 5 Hz | P4/P1 @ 20 Hz |
|---|---|---|---|---|
| L2/3 PC | 0.96±0.14 | 0.97; 0.85, 1.05 | 0.98; 0.88, 1.08 | 0.97±0.27 |
| L5b PC | 1.03±0.21 | 1.00; 0.58, 1.04 | 0.95; 0.84, 1.21 | 0.97±0.22 |
| L2/3 FSBC | 1.02±0.39 | 1.05; 0.52, 1.17 | 1.14; 0.42, 1.38 | 1.29±0.56 |
| L5b FSBC | **1.56±0.66** | 1.17; 1.00, 1.82 | **1.60; 1.01, 3.19** | **1.50±0.50** |
| Test | One way ANOVA **P=0.002** | Kruskal-Wallis ANOVA P=0.13 | Kruskal-Wallis ANOVA **p=0.03** | One way ANOVA **P=0.009** |

## Discussion

### Cholinergic modulation of BA input across dmPFC neurons

In general, Cch suppressed BA-evoked EPSCs in dmPFC layer 2/3 pyramidal cells, fast-spiking basket cells, and SST interneurons. BA-evoked EPSCs in layer 5b pyramidal cells, by contrast, showed only a modest reduction at the population level. Because layer 2/3 pyramidal cells contribute to communication with other cortical structures (Anastasiades and Carter, 2021, Little and Carter, 2013, Nagy-Pal et al., 2023), these findings suggest that cholinergic signaling may reduce the contribution of BA input to that signal processing. As previous work established (Anastasiades and Carter, 2021, Babiczky and Matyas, 2022, Cheriyan et al., 2016, Gabbott et al., 2005, Nagy-Pal et al., 2023), layer 5b pyramidal cells provide major subcortical outputs from the dmPFC. The relative preservation of their BA input, alongside reduced BA input to layer 5b fast-spiking basket cells and SST interneurons, raises the possibility that cholinergic signaling facilitates BA-driven dmPFC output to the midbrain and other subcortical regions by reducing feed-forward inhibition. This possibility remains to be tested directly, as changes in excitatory postsynaptic currents alone do not establish how pyramidal cell firing is affected.

The proposed reduction in feed-forward inhibition may be most pronounced at the beginning of a BA input train. In the presence of Cch, short-term facilitation of BA input to layer 5b fast-spiking basket cells could restore at least partially their recruitment during repeated BA activity and narrow the period of reduced inhibition. This effect should be relatively localized to layer 5b as the axons of these basket cells preferentially arborize within this layer (Nagy-Pal et al., 2023). Local excitation could further shape the time course of feed-forward inhibition because Cch can increase excitatory drive from pyramidal cells onto deep-layer fast-spiking basket cells (Tikhonova et al., 2018). This interpretation is consistent with evidence that reducing feed-forward inhibition promotes excitatory responses in dmPFC layer 5 pyramidal cells and can reveal BA-evoked pyramidal-cell firing *in vivo* (Dilgen et al., 2013, Lee et al., 2014).

### Cholinergic regulation of reciprocal synaptic communication between the BA and dmPFC

Previous studies have shown that cholinergic receptor activation reduces synaptic transmission from dmPFC afferents within the BA (Tryon et al., 2023). Cholinergic input also suppresses the activity of dmPFC-projecting BA neurons, both directly and indirectly through the recruitment of local interneurons (Kimchi et al., 2024). Together, these findings indicate that cholinergic signaling can reduce dmPFC input to the BA and the activity of BA neurons projecting back to the dmPFC. These results do not, however, establish a reduction in the overall activity of all BA neurons.

We found that BA-evoked EPSCs in BA-projecting dmPFC pyramidal cells were sensitive to Cch. Thus, cholinergic signaling can suppress BA input onto neurons that participate in the reciprocal BA–dmPFC circuit. Although cholinergic receptor activation reduced BA-driven excitation of fast-spiking basket cells and, to a lesser extent, SST interneurons in the dmPFC, other interneurons directly activated by cholinergic afferents through nicotinic acetylcholine receptors may also contribute to feed-forward inhibitory control (Abs et al., 2018, Jackson et al., 2018, Paul et al., 2017, Poorthuis et al., 2018). Cholinergic signaling may therefore alter the recruitment of local inhibitory circuits by BA inputs in a feed-forward manner rather than simply reduce feed-forward inhibition throughout the dmPFC. This re-organization of BA-driven feed-forward inhibition by cholinergic input may be a critical mechanism regulating signal transfer between cortical structures in general.

### Cholinergic receptors controlling the efficacy of BA inputs in the dmPFC

We found that atropine reversed the Cch-induced suppression of BA-evoked EPSCs in layer 2/3 pyramidal cells, indicating a contribution from muscarinic acetylcholine receptors. Because muscarinic receptor activation can recruit CB1 receptor-mediated signaling in cortical circuits, including the mPFC (Fukudome et al., 2004, Makara et al., 2007, Martin et al., 2015), we tested whether CB1 receptors contributed to the suppression observed here. BA-evoked EPSCs remained depressed after application of the CB1 receptor antagonist AM251 in all neuron types tested. Similarly, Tryon et al. (Tryon et al., 2023) found that muscarinic suppression of dmPFC inputs to the BA persisted in the presence of AM251 but was reversed by atropine. Muscarinic signaling does not invariably act independently of CB1 receptors as this study showed that AM251 reversed muscarine-induced suppression of midline thalamic inputs to the BA (Tryon et al., 2023). We also found that the M2/M4 receptor antagonist AF-DX 116 reversed Cch-induced suppression of BA inputs onto the tested dmPFC neuron types. These findings implicate the involvement of M2 and/or M4 muscarinic receptors in the regulation of BA-to-dmPFC synaptic transmission and, together with the findings of Tryon et al. (2023) (Tryon et al., 2023), suggest that muscarinic receptor-mediated signaling can regulate synaptic transmission in both directions of the reciprocal circuit. As AF-DX 116 does not distinguish M2 from M4 receptors (Buckley et al., 1989, Vilaro et al., 1992) the exact receptor type transmitting the cholinergic effect is unknown. While Allen Brain Atlas expression data suggest significantly greater expression of M4 receptors (Exp. number RP_071204_04_F09, https://mouse.brain-map.org/experiment/show/79591641) than M2 receptors (Exp. number RP_050331_01_G08, https://mouse.brain-map.org/experiment/show/70560343) in the BA, these regional measurements do not establish which receptor is present at BA axon terminals in the dmPFC or mediates the suppression we observed. While the Cch-induced reduction in BA input was present in most studied neuron types layer 5b SST interneurons were the exception, here neither AM251 nor AF-DX116 reversed the Cch-induced suppression of BA inputs. Further studies are needed to identify the receptors underlying this cholinergic effect.

In summary, our results show that muscarinic receptor activation suppresses excitatory BA input to the dmPFC in a cell- and layer-specific manner. M2 and/or M4 receptors contribute to this effect at most of the synapses tested. The resulting changes in excitatory drive and interneuron recruitment may shape local information processing and the influence of BA input on dmPFC subcortical output.

## Acknowledgments

We thank Becca Daye for excellent technical assistance and Dr. András Kun (Light Microscopy Imaging Center at Indiana University Bloomington) for kindly providing microscopy support. The content is solely the responsibility of the authors and does not necessarily represent the official views of the National Institutes of Health. Research reported in this publication was supported by National Institute of Neurological Disorders and Stroke (NINDS) of the National Institutes of Health under grant number R21NS140988. A total of 15 percent of this research was financed with US federal funds. A total of 85 percent of this research was financed with non-US governmental funds. ChatGPT (OpenAI) was used to assist with language editing.

## Funding

HUN-REN Hungarian Research Network

NIH R21NS140988

Linda and Jack Gill Foundation of Texas (TX)

IU Research

## Author contributions

Conceptualization: MRK, NH

Methodology: MRK

Investigation: MRK

Visualization: MRK

Funding acquisition: MRK, NH

Project administration: MRK, NH

Supervision: NH

Writing – original draft: MRK

Writing – review & editing: MRK, NH

